# Democratised, scalable resources for FAIR compliant bioimage data management

**DOI:** 10.64898/2026.12.16.774249

**Authors:** Stephen Fox, Laura C Murphy, Ewan MacDowall, Moni Choudry, John Ireland, Matthew Hartley, Aybuke Kupcu Yoldas, Ann P Wheeler

**Affiliations:** University of Glasgow; University of Edinburgh; European Bioinformatics Institute, Cambridge

## Abstract

The first two decades of the 21st century have been a renaissance for light microscopy and other types of bioimaging. However, in many places a gap remains between the capital investment in equipment for bioimaging and the resources available to manage the data output from those machines.

Here we present open solutions which ensure data output from bioimaging instruments are fully compliant with FAIR data principles of findability, accessibility, interoperability and re-useability and are compatible with community endorsed repositories for bioimage analysis data such as Bioimage Archive, EMPIAR and IDR. These tiered resources make no assumptions about user expertise, network infrastructure, IT resources or availability of research support. The resources are scalable meaning that as user expertise and infrastructure grows the resources can grow with them. Finally, our resources are fully compatible with community endorsed bioimage data management resources such as OMERO and enable data to be swiftly uploaded to the Bioimage Archive.

These resources are intended to democratise Bioimage data management for the wider community as there are no presumptions of investment from the host institution and they are openly accessible.

## Background

Since the millennium, the Bioimaging field has developed at huge pace; 25 years ago data from many imaging experiments were still being recorded by film cameras or stored on floppy disks. This has changed hugely with the advent of high-power computing and technical developments in microscopy. In the past decades the developments in high content screening, volume electron microscopy, large scale 3D imaging, super-resolution imaging and most recently bioimaging spatial-omics technologies have meant that the amount of data generated by a bioimaging study utilising new technologies can exceed that from 25 years ago by several thousand fold [1].

This has created resource gaps, which can be summarised as ‘What to do with all the data’. Two areas need to be addressed:

1. How to **analyse** the vast quantity of data to obtain suitable quantitative output
2. How to **manage** the huge number of files so they can be found at a later date for publication or re-analysis, and the experimental information within the files can be extracted for reproduction of experiments.

The specialist post of Bioimage analyst, which is increasingly prevalent in larger Bioimaging facilities, has been devised to address the first challenge of data analysis [2]. This role involves writing code to enable quantitative analysis of images outputted from Bioimaging systems and can involve supporting researchers use pre-packaged commercial software such as Imaris, Arivis, Amira and open-source software including Napari, CellProfiler, Fiji/ImageJ and others.

The second area of managing the Bioimaging data through librarianship / or stewardship, is still an area of challenge. While quantitative image can provide insights which can revolutionise biomedical research, it lags behind genomics and proteomics in data standardisation, sharing and analysis due to the variable methodologies, proprietary formats and lack of routine use of robust repositories [1].

To address this the BioFAIR project was launched in 2020 https://biofair.uk/ BioFAIR seeks to advance life science research by improving the Findability, Accessibility, Interoperability, and Reusability (FAIR) of research data. Enabling more efficient and transparent research practices that accelerate discoveries and improve health outcomes. BioFAIR has expedited agreeing community standards for metadata and ontology in Bioimaging in synergy with projects such as QUAREP-LiMi, OMEZarr, FAIR-Figures and others [3-8].

The Open Microscopy Environment have made a significant contribution to ensuring Bioimaging data are FAIR, together with organisations such as Euro-BioImaging [https://www.eurobioimaging.eu/], Riken and Global Bioimaging championing the cause [3]. Work here includes:

- Defining minimal information for distribution and reuse of data [9]
- Lobbying of repositories for deposition of Bioimage data [10]
- Provision of an open source tool, Bioformats (https://www.openmicroscopy.org/bio-formats/), which reads the proprietary file formats generated by commercial Bioimaging equipment and can output the metadata required for reproduction of instrument settings [11]
- Development of an interoperable file format containing metadata which can be utilised for compliance with FAIR, [6, 8, 12]
- Provision of OMERO and platforms for FAIR and secure central repository for Bioimage data [12].

Despite these huge efforts, at the turn of 2020s reports continued to show that metadata on imaging methods were vastly under-reported in biomedical research [13]. The community responded by setting minimal community standards for the documentation, storage and annotation of Bioimaging data through the REMBI, (REcommended, Metadata for BioImaging), initiative [14]. The Bioimage Archive adopted REMBI standards as a pre-requisite for deposition of data, and also provide citeable reference for the stored data [15]. This was followed by journals and funders increasingly asking that complex data is submitted into these repositories for posterity and reproducibility [16].

While this is welcome and a hugely positive step forwards in the integrity of the Bioimaging field, it brings its own divisive issues. Some institutes are able and willing to invest in high quality bioimage data management, and staff such as Data Stewards / Data managers to support this, others find themselves less able to do so. This creates an inequality in Bioimaging data management for the bench researcher and Bioimaging core facility support teams.

## Results/ Outputs

A 2024 survey of Edinburgh Bioimaging members, who are a collective of Imaging Scientists, core facility managers and research technical professionals at Universities in the Edinburgh ‘metro’ area UK found that the infrastructure for support of Gold Standard resources was inconsistent across the institution. This was in line with results of other surveys conducted at wider scale [17]

To support the most complex Bioimaging experiments within Edinburgh Bioimaging the ideal standard was:

a. fast IT networking to all core facility Bioimaging instruments and analysis machines, with 10Gb ports,
b. an integrated virtual server environment connected to a maintained secure data centre,
c. highly skilled IT professionals available to support that
d. sufficient person power with in Bioimaging labs or core facility teams to leverage these resources.

Of fifteen core facilities / labs included in the Edinburgh Bioimaging data management project most did not have all of these resources in place. There was huge goodwill and excellent support within the University for this. However, the workload involved in managing the step change has it very challenging for all core facilities and Bioimaging labs to immediately adapt to the changed requirements for Bioimage data reporting.

While expert staff for support of image acquisition, data analysis, data storage and data management were present, the University estates can have challenges including:

- Bioimaging is decentralised in many departments and institutes within the same university, spread over a wide area
- The need for 10 Gb or better network ports and cabling not being part of original building / estate design.
- New Bioimaging technologies being accommodated in rooms not designed for that purpose, with limited opportunities for installing network ports or rewiring.
- Differences in provision of support for Bioimaging throughout both Universities in Edinburgh Bioimaging, e.g. availability of technical staff, dedicated IT specialists, specialised data managers.

Having discussed these results with other facilities within the Bioimaging UK and Euro-Bioimaging networks, it seemed the situation in Edinburgh was not unique [17].

Taken together, a more practical solution for Bioimaging-Research Data Management which would enable students and contract research staff (e.g. Postdocs) to record FAIR compliant metadata in settings where infrastructure for Bioimage Data management was developing, would be an asset to the Bioimaging community. The solution should make no assumptions about end users’ ability to access IT or research data management support. Finally, the solution should be capable of scaling up and integrate with FAIR compliant Bioimage data management solutions, such as I-Rods **(https://irods.org/)**, BisQue [18] and OMERO[19] as they are implemented.

With support from the Bioimage Archive [15] and Euro-Bioimaging, we devised easy to use resources which enable the recording of minimal information for Bioimaging, compliant with the REMBI[14] framework. These resources can be as simple as two excel spreadsheets but are adaptable to many other formats (Table 1) and can scale up dependent on level of IT resource and staff availability. The resources are flexible enough to be implemented in any research institution.

### Case studies

The resources provided build on one another and can be used in sequence as the data management infrastructure in the local institution develops.

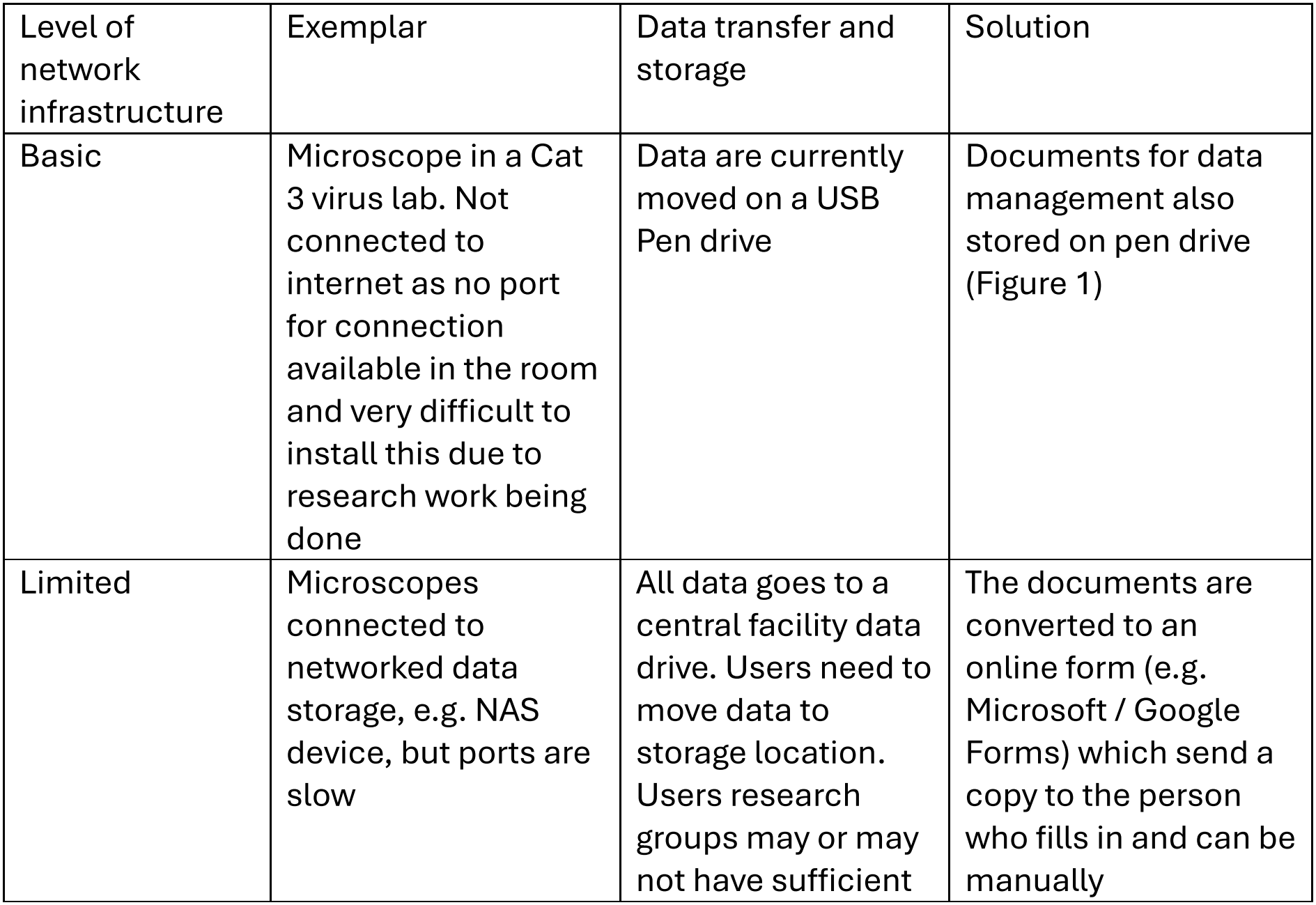
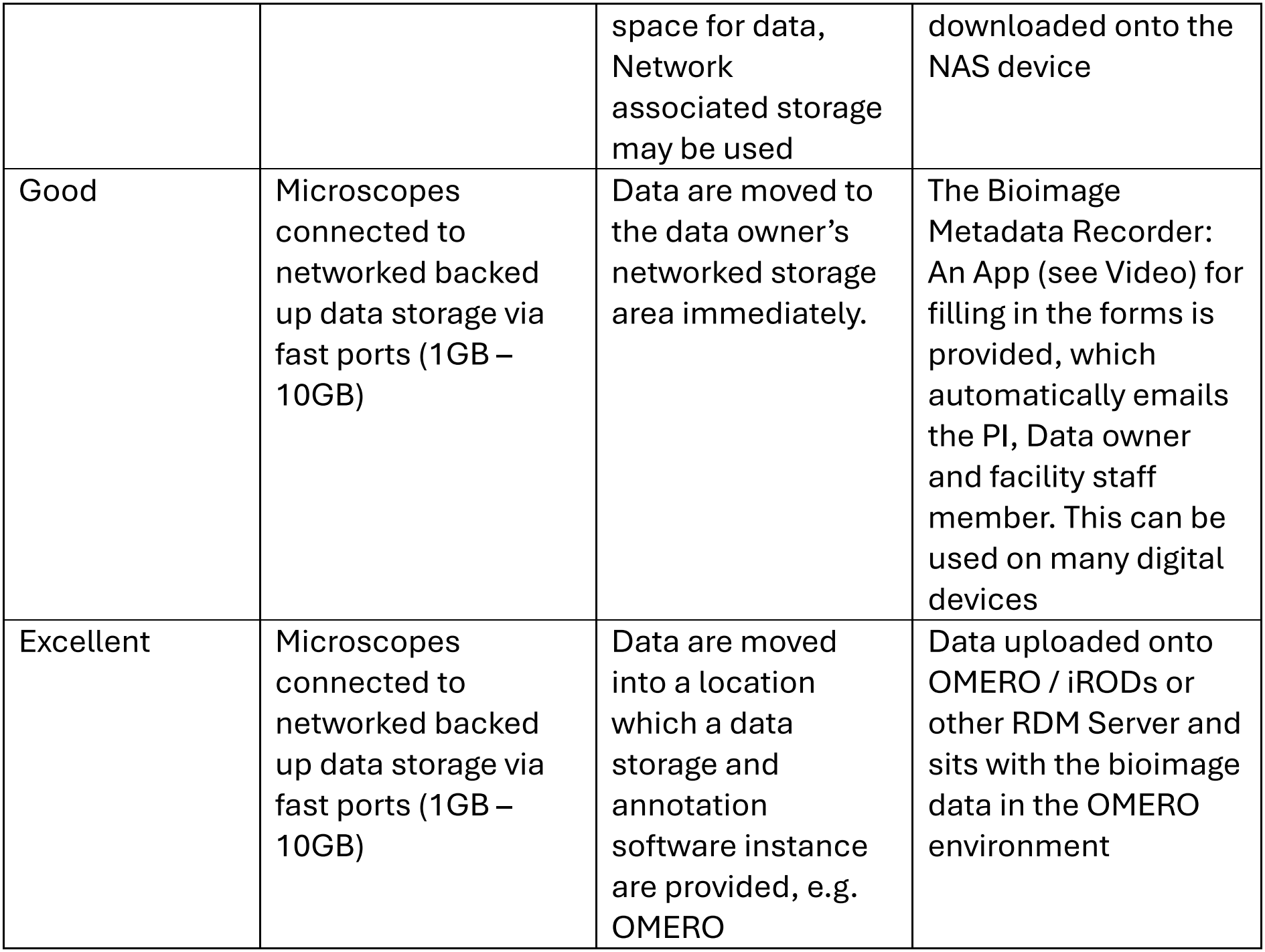

### Basic implementation

The basic tools are two files which are forms for Image Acquisition (including biosample and specimen information) and Image analysis. These are separate as input from users and Bioimage Analysts indicated that the same image dataset could be analysed multiple times sometimes even by different individual researchers. An image dataset should have one acquisition form, but can potentially have many Analysis forms dependent on the work done. These analysis forms can be filled in and added at any time as the analysis is done (Figure 1). The forms were developed in consultation with Bioimage Archive team to ensure they are compliant with the submission requirements of the Bioimage Archive. Use of these forms enable capture of all of the data and metadata required for submission to the Bioimage Archive at the point the data are created. Dating and version control of the forms allows them to be updated should community guidance (**Figure 1**)

**Figure 1:**
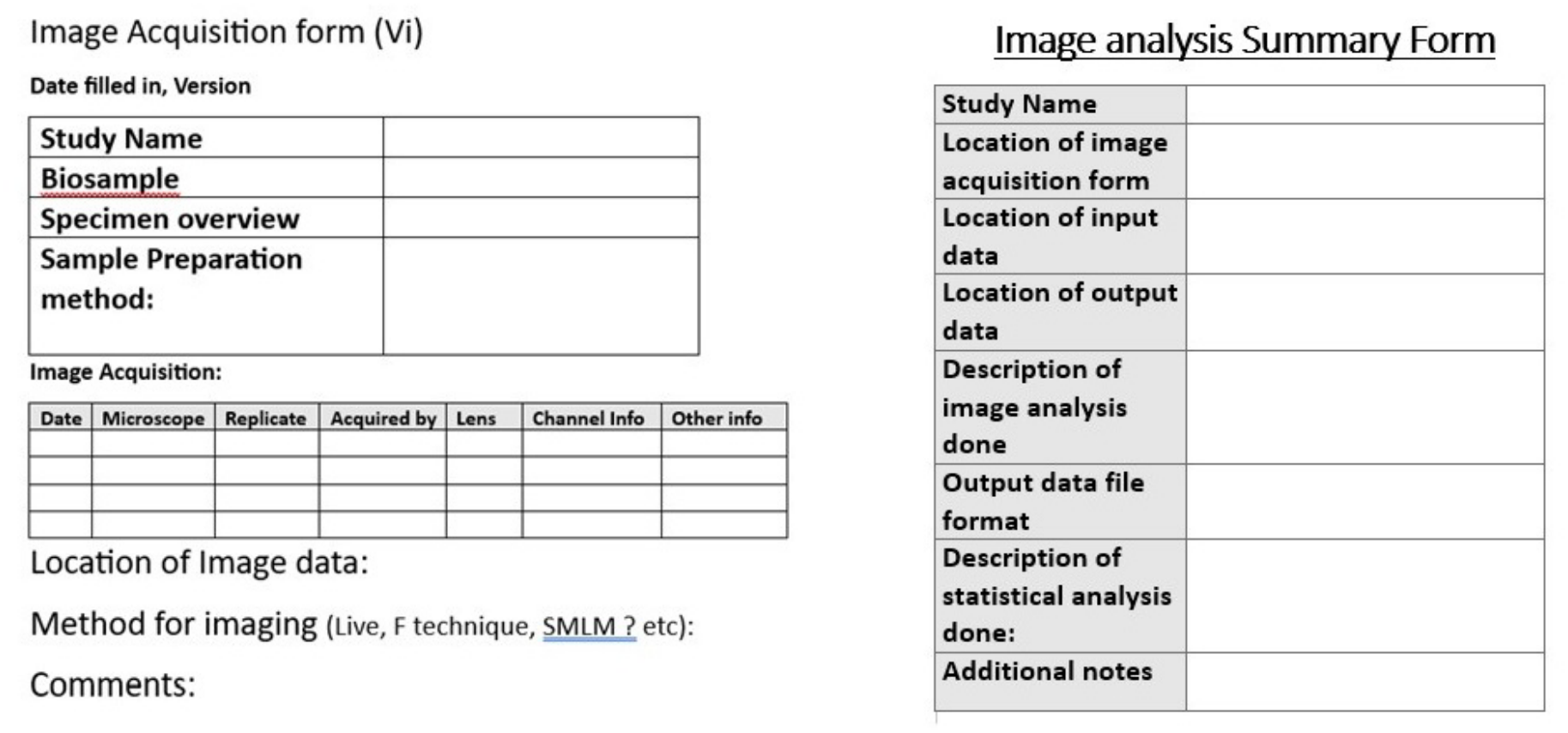
Basic implementation of the Bioimage Metadata Recorder. Two forms for Image Acquisition and Image analysis which can be stored in a generic file format such as .csv or .doc / .xls and saved in the same folder as the Bioimage data

### Limited implementation

To enhance robustness and reproducibility of these forms we provided them as a HTML/JavaScript version using the bootstrap framework (https://getbootstrap.com/) (**Figure 2A**). It allowed users to fill in the required data and upload additional documents (Image acquisition and Image analysis.). This webform was then sent to a PHP page which:

**Figure 2:**
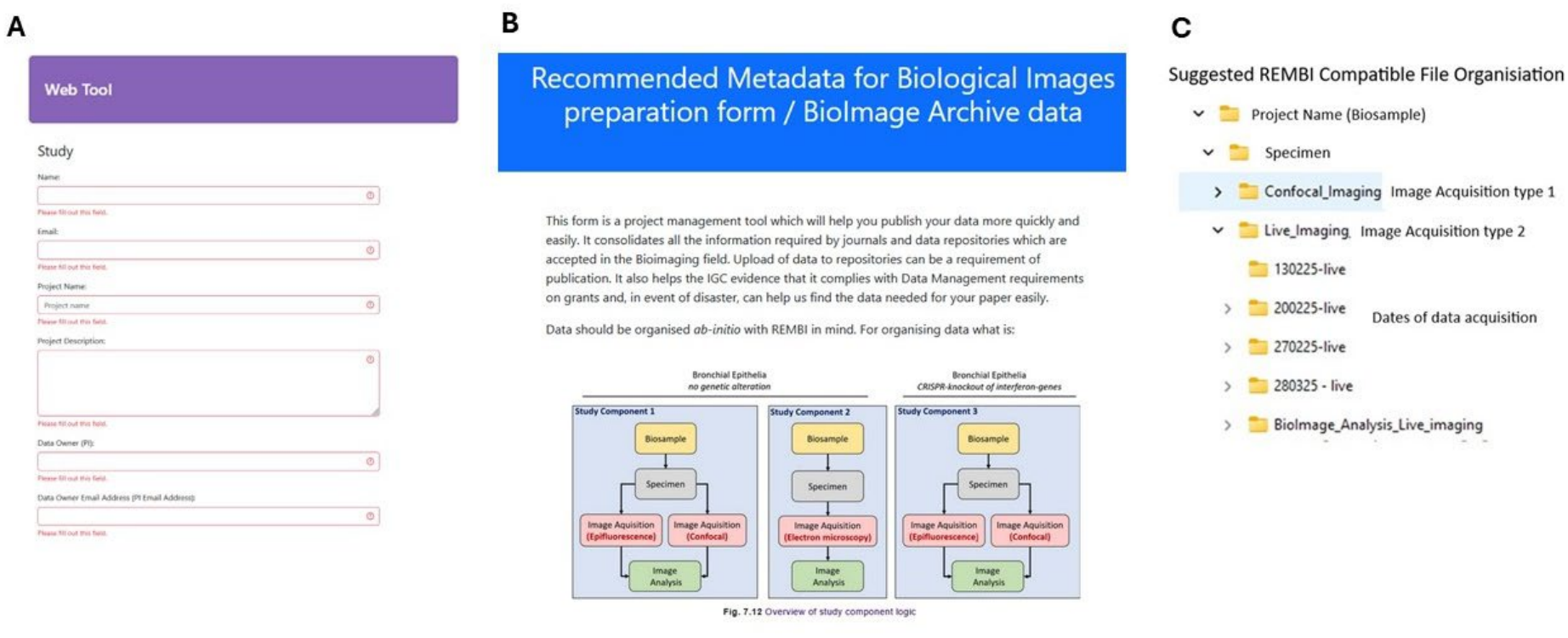
The Webapp designed to be REMBI compatible and implemented through Bootstrap.org and PhP

1. Wrote the data to a configurable location – such as a network location of a user drive.
2. Sent email to the users, line manager, data manager and the imaging facility depending on how the webform was configured.

This Limited implementation ensured that the master template remained unalterable, and could be provided in our core facility intranet site (MS-Sharepoint), and within the core facilities of other Edinburgh Bioimaging partners. This helped local microscope users log experimental details, tag files with standardized metadata, and prepare datasets for local servers (like OMERO) or public repositories. Having the form online widened access to all facility users, not just those who had the files with the forms. It also ensured a consistent master template was always available (rather than being lost on a USB stick somewhere).

This digitised form provides recommendations regarding structuring of data for storage and is dated for versioning, which is important if community standards change in the future. (**Figure 2B and C**). As part of the implementation of the webform we made it possible to resubmit the same Image Acquisition form with a different image analysis form which acknowledges that raw image data can be analysed in several different ways by different staff throughout the course of a study and save it with other ‘editions’ of the Image analysis form. In our implementation of the webform the header of the form was taken from the original REMBI paper [14] and Bioimage Archive [10] (**Figure 2B**). This serves as a reminder for how to structure data when saving on an internally hosted backed up data storage environment, generally provided by the researcher institution. Finally, a descriptor of how data should be structured in terms of nested files is provided at the bottom of the form (**Figure 2C**).

Taken together this was a step forwards with compliance with current community standards for FAIR Bioimaging. In other settings it would also be possible to convert the forms to work with Microsoft Forms or Google Forms, particularly if local IT expertise with the bootstrap framework weren’t available. Authors note that the implementation of online forms from third party providers must be compliant with General Data Protection Regulations and advice should be sought locally regarding this.

### Good tier

Here we have developed an html app termed the Bioimage Metadata Recorder. This was done by taking our manually coded implementation of the Webform (Figure 2) and refining this for a broader audience using AI tools provided by ELM (Edinburgh Large-scale Model), the University of Edinburgh secure AI gateway, using the [Claude 5.5 OPUS] model. All generated code was reviewed, tested, and modified by the authors to ensure correctness and alignment with research objectives.

The Bioimage Metadata Recorder, is an open-source web app which walks bioimaging users through recording the metadata required by the BioImage Archive (REMBI-aligned) (**Video 1**). The Bioimage Metadata Recorder comprises

- A HTML file that runs in any modern browser (no install).
- Two embedded forms: Image acquisition and Image analysis.
  - Similarly to the ‘limited tier’ webforms the template of these forms are unalterable by the end user and as previous tiers comply with current community guidelines for Bioimaging Metadata recording.
- Optional facility server: saves submissions and emails them automatically.
- Proxied community endorsed controlled vocabularies and ontologies to ensure the data recorded are interoperable
- Information regarding how to deploy a backend server which enables the Bioimage Metadata recorder to email named recipients and store cached copies of records
- Check boxes / dropdown menus to enable use on a variety of media (e.g. smart phones, tablets in labs) and enhance usability

The minimal implementation version of the Bioimage Metadata Recorder is a .html file, this can be installed on any web browser. The export feature (Export Excel) and Print / Save Pdf functionality will work out of the box. The email feature will not work until the ‘back end’ of the app has been implemented. The app can also store records itself in json format. This needs to be stored in a local drive, git repository, or SQL server in accordance with the end user’s local institutions IT regulations.

For full implementation of the Bioimage Metadata Recorder, a Flask backend server (Python) or Microsoft Power Automate are needed (Supplementary code). Once this is installed the Bioimage Metadata Recorder will email the sys-admin, submitter, and data owner. The implementation of this took us around 30 mins and requires a system administrators support. The Flask backend server relies on an installation of Python 3.10+ on a Linux or Windows server that can see the storage location containing the Bioimaging data. To set up and test the flask back end please see **Supplementary code** and https://git.ecdf.ed.ac.uk/awheeler/fair_bioimage_metadata_recorder

The data flow upon completion of the form and submission is illustrated in (**Figure 3A)**. For more information on how to deploy the Bioimage Metadata Recorder and manage data security please see the Supplementary code.

**Figure 3:**
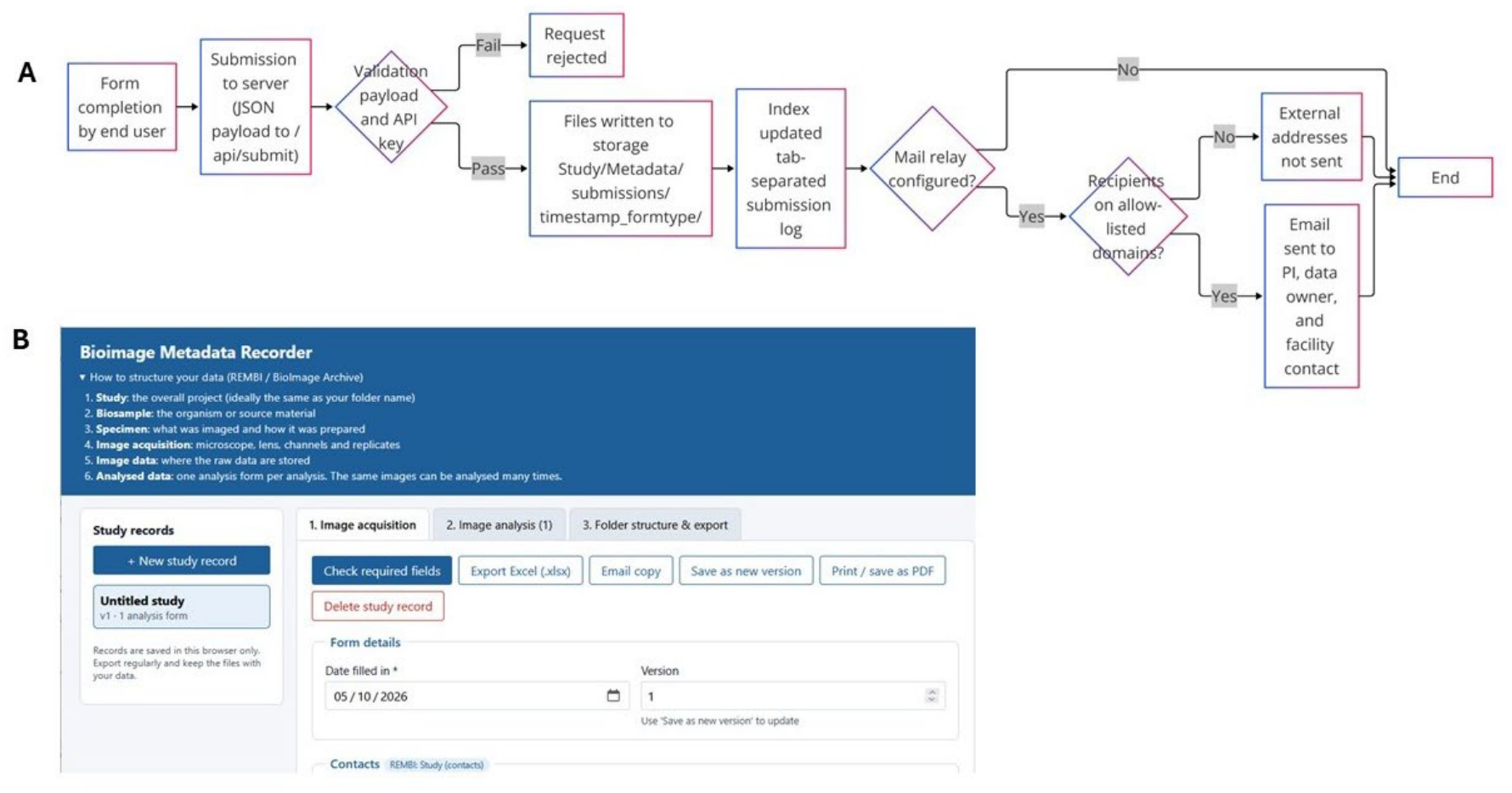
(A) Data Flow upon submission of the form to the Bioimage Metadata Recorder (B) Bioimage Metadata Recorder front page screenshot. For full visualistion see supplementary video

The Bioimage Metadata Recorder proxies controlled-vocabulary look-ups (NCBI Taxonomy, FBbi, Cell Ontology, UBERON) to the EMBL-EBI Ontology Lookup Service (Jupp et al., 2015) on behalf of the client, avoiding cross-origin and firewall restrictions encountered when querying the service directly from a browser on an institutional network. This increases interoperability and ensures that some of the recorded to existing agreed community standards. We note this is an evolving space and future edition of the Bioimage Metadata Recorded may be necessary as more community standards are agreed.

Finally ease of use is a huge barrier in adoption. The Limited version was most easily engaged with on a workstation, and the time taken to fill the form in was still fairly considerable. The Bioimage metadata recorder implements more checkboxes and dropdown menus speeding access. There is a comments box for any information the user feels is necessary which isn’t included elsewhere in the form. There is also a dropdown menu in the top of the first page advising on data structure (**Figure 3B**).

### Excellent tier

–Compatible with an existing Research Data Management Platform. This version combines the output of the Bioimage Metadata Recorder with an existent Research Data Management Platforms for Biosciences, here we discuss OMERO specifically. The OMERO platform is open source and widely adopted for Bioimage data management in the Bioimaging community [19]. The integration between OMERO and the output of the Bioimage Metadata Recorder is straight-forward. The JSON file or Excel output file outputted from the Bioimage Metadata Recorder can be associated with a project folder in OMERO using the “Attachments” function in project folder (**Figure 4**).

**Figure 4:**
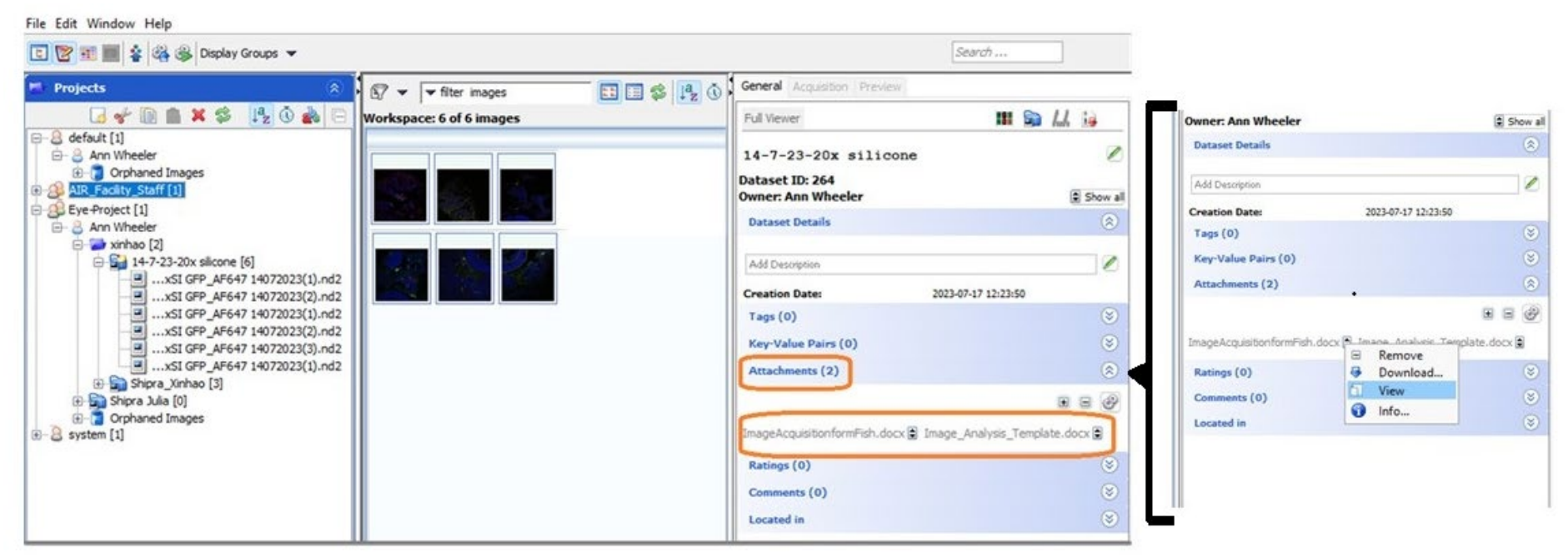
Integration of the Bioimage Metadata App output with OMERO

This enables the pipeline to scale-up as even the documents generated in the ‘Basic’ and Limited tiers of the RDM hierarchy can be retrospectively associated with an OMERO server if one is set up and populated in the future – provided the Metadata documents have been kept in a folder together with the Bioimage data. Then going forwards Data acquisition and Data analysis forms can be attached into the parent ‘project’ folder in OMERO as the project develops. The OMERO team are currently developing a tool which outputs from OMERO directly to the Bioimage archive, with resources such as the OME command-line utility see (https://github.com/ome/omero-cli-transfer)

For data submission, the Bioimage Archive requires a file list and they provide their own file list generator for this [15]. For further information and guidance on file list requirements for the Bioimage Archive see:

https://www.ebi.ac.uk/bioimage-archive/help-file-list/

or for interactive content check https://www.ebi.ac.uk/training/online/courses/bioimage-archive-quick-tour/submitting-data-to-bioimage-archive-2/preparing-file-list/file-list-generator-clone/

## Conclusions

Reproducibility in bioimaging is a necessity, and robust data management plays a critical role in maintaining data integrity and fostering trust within the research community. However, many institutions and research groups face infrastructure limitations that prevent the adoption of gold-standard bioimage data management tools, thereby exacerbating inequalities in access for bench researchers.

To address this, we have developed an open-source, user-friendly, and scalable solution designed to ensure bioimaging data compliance with FAIR principles for community use. These resources are compatible with community-endorsed repositories for Bioimage Analysis data such as the IDR, EMPAIR, and the Bioimage Archive, and can work with open source Bioimage data management platforms such as OMERO. Our easy-to-use resources enable the recording of minimal information for Bioimaging, compliant with the REMBI standards. These resources can be adapted to various formats and can scale up depending on the level of IT resource and staff availability.

We hope our solutions can be useful to the wider research community in several ways:

1. **Improved data management**: The scalable resources can help researchers manage their Bioimaging data more efficiently, ensuring that it is properly stored, annotated, and shared.
2. **Increased reproducibility**: By making Bioimaging data more findable, accessible, and reusable, the solutions can contribute to increased reproducibility in the field.
3. **Reduced inequality**: The open and adaptable nature of the solutions can help reduce the inequality in Bioimaging data management, enabling researchers with limited resources to manage their data effectively. It also provides an ‘easy entry point’ for those who have never used REMBI metadata schema for data management before.
4. **Enhanced collaboration**: The solutions can facilitate collaboration among researchers by providing a standardized framework for data management, making it easier to share and reuse data.

Taken together the Bioimage-Metadata-recorder has been created as an open source resource to address a critical need for scalable and adaptable data management solutions. Our solution is democratised, allowing scientists, clinicians, and students to ensure the methodology used to acquire and analyse complex biological images is fully compliant with FAIR principles without the need for expensive commercial licenses or advanced programming skills.

## Supporting information

https://git.ecdf.ed.ac.uk/awheeler/fair_bioimage_metadata_recorder

## Acknowledgements

The authors acknowledge Euro-BioImaging ERIC (https://ror.org/05d78xc36) for providing access to services and Advice via the Fair Data Service and Isabel Kemmer for advice and discussions. We also thank the wider Edinburgh Bioimaging community for feedback into ‘the web-app’ and for the Advanced Imaging Resource users for discussions and suggestions.

