## Supplementary material for "Democratised, scalable resources for FAIR compliant bioimage data management": https://git.ecdf.ed.ac.uk/awheeler/fair_bioimage_metadata_recorder

### Supplementary code:

All code are available at: https://git.ecdf.ed.ac.uk/awheeler/fair_bioimage_metadata_recorder

Video 1 is available at: https://git.ecdf.ed.ac.uk/awheeler/fair_bioimage_metadata_recorder/-/blob/main/BioImage_Metadata_Recorder.mp4?ref_type=heads

**Deployment.** The application should be deployed on the end users institutional server, running behind [e.g. using reverse proxy, e.g. nginx] to provide HTTPS termination and, where applicable, integration with institutional single sign-on. The service can be configured to run continuously via systemd (Linux) or a scheduled Windows task, ensuring it restarts automatically in the event of failure.

To better manage Security & data protection the Bioimage Metadata Recorder only stores Personal data (names, emails) when the app is pointed to a STORAGE_ROOT location. To comply with GDPR we advise users not to commit the Flask server’s .env file for a given data storage use case to a location which may be vulnerable to external users. Retention periods for data must be checked with the end users data-protection officer.

To use the Bioimage Metadata recorder the HTML file → should be kept in the lab shared drive or facility website. The Excel export → the study folder next to the raw data.

To support routine deposition of metadata at the "Good" infrastructure tier (Table 1), a lightweight server-side component was implemented using the Python micro-framework Flask (v3.0) (Grinberg, 2018 - https://github.com/miguelgrinberg/flasky?googsrc=ai-uk), served in production via the WSGI server Waitress (v3.0). The server performs three functions: (i) hosting the client-side application so that users access a single institutional URL rather than a locally stored file; (ii) saving each submitted metadata record, together with its associated Excel workbook, to institutional research-data storage; and (iii) notifying relevant personnel (principal investigator, data owner, facility staff, and the submitting researcher) by email, with the completed workbook attached as supporting documentation.

The server requires Python ≥3.10 and the packages Flask, Flask-CORS, python-dotenv, requests, and Waitress (full version pins are provided in requirements.txt, Supplementary Code). Deployment-specific parameters (storage location, permitted email domains, outgoing mail relay, and an optional shared API key) are defined in a single environment file (.env), separating configuration from source code in accordance with the twelve-factor application model (Wiggins, 2011). No credentials are hard-coded in the application.

### Flask backend:

To implement that App the HTML file needs to be placed in the same folder as app.py. The environment file (.env)will require editing (fill in STORAGE_ROOT, FACILITY_EMAIL, ALLOWED_EMAIL_DOMAINS, SMTP settings).

#### What the backend does

| Function | Detail |
| --- | --- |
| **Serves the app** | Users open a web address instead of a file. The app detects the server and shows a **Submit to facility** button. |

| Function | Detail |
| --- | --- |
| **Saves every submission** | It saves to facility storage (for example DataStore) using the manuscript's structure: Study_Name/Metadata/submissions/<date-time>_<kind>/. Each submission contains the Excel workbook, the re-importable JSON record and a text summary. |
| **Keeps a submissions index** | A single submissions_index.csv lists every submission, which is useful for facility staff and research data managers. |
| **Emails copies** | It emails the PI, data owner, facility staff, research data manager and submitter, with the Excel and JSON files attached. This matches the "Good" tier in Table 1. |
| **Restricts email recipients** | It only emails addresses in approved domains, such as ed.ac.uk, so it cannot be misused to send spam. |
| **Ontology proxy** | It forwards ontology searches to EMBL-EBI OLS, with caching. This helps where browsers or firewalls block direct requests. |
| **Optional API key** | It can require a shared key before accepting submissions. |

### Folder layout on the server

```
bioimage-recorder/
├── app.py
├── bioimage-metadata-recorder.html   (the completed app file)
├── requirements.txt
├── .env (your settings, created from .env.example)
└── logs/  (created automatically)
```

**Dependencies**. The server requires Python ≥3.10 and the packages Flask, Flask-CORS, python-dotenv, requests, and Waitress (full version pins are provided in requirements.txt, Supplementary Code).

**Configuration.** Deployment-specific parameters (storage location, permitted email domains, outgoing mail relay, and an optional shared API key) are defined in a single environment file (.env), separating configuration from source code in accordance with the twelve-factor application model (Wiggins, 2011). No credentials are hard-coded in the application.

### Set up Steps:

1. **Install (needs Python 3.10 or later) -** Lines starting with # are comments.

```
cd bioimage-recorder
python -m venv venv
# Windows:      venv\Scripts\activate
# macOS/Linux:  source venv/bin/activate
```

```
pip install -r requirements.txt
```

**Environment (.env) example -** Copy this to a file named .env and edit the values. Lines starting with # are comments.

**2. Configure. Copy .env.example to .env. At minimum, set:**

- STORAGE_ROOT
- FACILITY_EMAIL
- ALLOWED_EMAIL_DOMAINS

**3. Run and test locally. -** Open using python app.py

Work through these checks:

- Open http://127.0.0.1:8080. The status bar should show **Connected to facility server**, and a **Submit to facility** button should appear.
- Go to http://127.0.0.1:8080/api/health to confirm the server responds.
- Type zebra in Biosample. Suggestions now come through the server.
- Submit a test form, then check the new folder in STORAGE_ROOT and submissions_index.csv.

**4. Enable email.** Ask your IT service for the **SMTP relay host, port and security settings**, then fill in the SMTP_ lines. Many universities provide an internal relay on port 25 that needs no password for on-campus servers. Restart the server after editing .env.

**5. Make it available to users.**
